# 1K1, an HGF/SF mimetic agonist, improves glucose homeostasis and attenuates features of metabolic dysfunction-associated steatotic liver disease (MASLD) in mice

**DOI:** 10.64898/2026.12.10.772605

**Authors:** Ilyes Raho, Nadim Kassis, Adam Al Argha Al Masri, Shiou-Ping Hviid-Chen, Zahra Boudra, Romane Bertrand, François Mifsud, Hugo de Jonge, Amar Abderrahmani, Christophe Magnan, Jérôme Vicogne, Céline Cruciani-Guglielmacci

## Abstract

Metabolic dysfunction-associated fatty liver disease (MAFLD) is a pathology characterized by excessive lipid accumulation in the liver, closely associated with metabolic risk factors such as obesity and type 2 diabetes. This ectopic lipid accumulation, resulting from the inability of adipose tissue to properly store fats, leads to hepatic lipotoxicity responsible for chronic inflammation. In the long term, this inflammation may progress to severe complications such as fibrosis, cirrhosis, or hepatocellular carcinoma. Despite significant advances in our understanding of this disease and the recent emergence of new pharmacological approaches, the management of MASLD remains a major therapeutic challenge. In this context, the HGF/SF/c-MET axis (Hepatocyte Growth Factor/Scatter Factor/c-Mesenchymal-Epithelial Transition factor) has attracted particular interest. Initially characterized for its mitogenic and regenerative properties, this signaling axis also plays a role in cell survival, tissue repair, and the regulation of various metabolic processes. These properties have led to the development of molecules capable of reproducing some of the effects of HGF through activation of its cognate receptor, c-MET. We evaluated here a form of the small, naturally occurring, HGF/SF fragment NK1, called 1K1, which has been produced using protein engineering techniques and was shown to be more stable than the native HGF/SF. We used a model of C57Bl6/j mice fed with a HF-CD (high-fat calory diet) with glucose/fructose supplementation in the drinking water, for 8 weeks and tested the curative potential of 1K1. We used elafibranor, a dual PPARα/δ agonist as an active comparator in this study. We evidenced a lower body weight gain in mice treated with 1K1, with lower fat mass and a significantly improved basal glycemia. Glucose tolerance was also improved in male treated with the higher dose of 1K1, associated with lower insulin secretion during the test. We evidenced a reduced liver lipid accumulation in both males and females, and improvement in circulating lipids profiles in mice treated with 1K1, while elafibranor treatment led to unchanged glucose tolerance, lower steatosis and hepatomegaly. Taken together, these data highlight the therapeutic interest of 1K1 for the treatment of prediabetes and MASFLD.

## 1. Introduction

Obesity is currently a major public health issue, with a steadily increasing prevalence worldwide (“Global, Regional, and National Prevalence of Adult Overweight and Obesity, 1990–2021, with Forecasts to 2050” 2025). It represents a significant societal and healthcare challenge for individuals, healthcare systems, and national economies (Rubino et al. 2025). Long considered to result primarily from an imbalance between energy intake and energy expenditure, obesity is now recognized as a complex, chronic, and multifactorial disease involving genetic, biological, environmental, behavioral, and socioeconomic factors. From a pathophysiological perspective, obesity is characterized by excessive fat accumulation in adipocytes, which can disrupt whole body energy homeostasis and increase the risk of associated comorbidities, such as metabolic and cardiovascular diseases (Goossens 2017). Among them, type 2 diabetes mellitus (T2DM) and metabolic dysfunction-associated steatotic liver disease (MASLD) also have an increasing prevalence worldwide (DeFronzo et al. 2015; En Li Cho et al. 2023). T2DM is considered as a major contributor of MASLD, driving hepatic and extrahepatic adverse outcomes at an accelerated pace, while MASLD increases the likelihood of T2DM onset by deteriorating glucose homeostasis (Qi et al. 2026).

MASLD is currently one of the leading causes of chronic liver disease worldwide. Its development and progression rely on complex pathophysiological mechanisms involving, in particular, insulin resistance, adipose tissue dysfunction, ectopic lipid accumulation, lipotoxicity, inflammation, and, in more advanced stages, hepatic fibrosis (Hagström et al. 2024). Despite significant advances in our understanding of this disease and the recent emergence of new pharmacological approaches, the management of MASLD and its advanced forms remains a major therapeutic challenge(“EASL-EASD-EASO Clinical Practice Guidelines on the Management of Metabolic Dysfunction-Associated Steatotic Liver Disease (MASLD)” 2024; Caponio et al. 2026). Its multifactorial nature and the considerable heterogeneity of its progression make it particularly difficult to identify a single therapeutic strategy capable of simultaneously targeting metabolic alterations and the associated hepatic lesions. Therefore, there is a need to identify and investigate new molecular pathways that could act on multiple components of the disease; of note, a beneficial action on body weight, fat mass and glycemia control would be valuable and indirectly improve hepatic health.

In this context, the HGF/SF/c-MET axis (Hepatocyte Growth Factor/Scatter Factor/c-Mesenchymal-Epithelial Transition factor) has attracted particular interest. Initially characterized for its mitogenic and regenerative properties, this signaling axis also plays a role in cell survival, tissue repair, and the regulation of various metabolic processes (Bottaro et al. 1991; Gherardi et al. 2006). These properties have led to the development of molecules capable of reproducing some of the effects of HGF through activation of its cognate tyrosine kinase receptor, c-MET. Indeed the limited stability and tissue diffusion of native HGF/SF has led to various search of HGF/SF mimics for therapy (de Nola et al. 2022).

We evaluated here a form of the small, naturally occurring, HGF/SF fragment NK1, called 1K1, which has been produced using protein engineering techniques by J. Ross and E. Gherardi (Ross et al. 2012). This protein was shown to be more stable than the native HGF/SF, and displayed a reduced affinity for heparan sulfate, thus ensuring better tissue distribution in the organism. In cultured human hepatocytes, Ross et al. evidenced proliferative and antiapoptotic effects (Ross et al. 2012). Of interest, human HGF/SF binds mouse met with full affinity, allowing the use of mouse preclinical models for testing the activity of HGF/SF and its agonists for therapy (Nakamura et al. 2011). Besides its in vitro effects, 1K1 increased liver DNA and mass acutely in vivo, enhanced acute regenerative repair, and has been shown to reduce liver fibrosis after 4 weeks of continuous treatment in mice treated with the fibrosis-inducer CCl_4_ (Ross et al. 2012).

In the present study, we tested the curative potential of 1K1 in a mouse preclinical model of MASLD and evidenced improvement of liver features and overall glucose homeostasis. We used a model of C57Bl6/J mice fed with a high-fat calory diet with glucose/fructose supplementation in the drinking water (noted HF-HC, high fat, high calory), for 8 weeks (Liu et al. 2018). This approach is closely similar to the setting of the disease in humans, which is associated with an unbalanced diet and the consumption of highly sugar-sweetened beverages; MASLD has therefore sometimes been referred to as the “soda disease.” Following disease induction, the animals were treated with 1K1 to assess its potential therapeutic effect through activation of the HGF/c-MET axis, particularly in comparison with elafibranor, a dual PPARα/δ agonist which served as an active comparator in this study (Briand et al. 2020; Zhang et al. 2023; Perakakis et al. 2021).

## 2. Materials and methods

### 2.1. Animals and experimental design

Wild-type C57BL/6J mice were obtained from Janvier Labs (Le Genest-Saint-Isle, France). Equal numbers of male and female mice were included in all experiments (n= 5 males and n=5 females in each group, repeated three times). To induce metabolic and hepatic alterations characteristic of MASLD/MASH, mice were fed with a high-fat high carbohydrates (HF-CD) diet for 8 weeks, together with drinking water supplemented with glucose (18.9 g/L; 105 mM) and fructose (23.1 g/L; 128 mM). Food and glucose/fructose-supplemented drinking water were renewed three times per week. A control group was maintained on a standard chow diet (CD). After 8 weeks of diet, a first metabolic phenotyping was performed to characterize diet-induced metabolic alterations. Mice were then allocated to the different experimental groups and treated for 3 weeks, while remaining on their respective diets. Two groups of HF-CD-fed mice received 1K1 at either 1.25 or 5 mg/kg body weight/day. Control mice fed with a standard chow diet (CD) or HF-CD received PBS, while an additional HF-CD-fed group received elafibranor at 30 mg/kg/day by oral gavage. At the end of the 3-week treatment period, a second metabolic phenotyping was performed to assess the effects of the treatments. Animals were housed in temperature– and light-controlled rooms (24 ± 0.5°C; 12-h light/12-h dark cycle) and had ad libitum access to food and water throughout the experimental period. All the animal experiments received the approval of the French national ministry for Research under the reference APAFIS #43789-2023031821115484 v10.

### 2.2. Assessment of Met signaling in mice following 1K1 administration

In order to define 1K1 concentrations for the chronical study, we used 5 mice acutely injected with increasing doses of 1K1 and collected livers after 12 min. Protein concentration was determined (BCA protein assay Kit, Pierce, Thermo Fisher Scientific). The same protein amount (usually 20–30 μg) of liver extracts was separated by NuPAGE gel electrophoresis (4–12% Midi 1.0 mm Bis-Tris precast gels, Life technologies) and electrotransferred to polyvinylidene difluoride membranes (Merck Millipore). The membrane was cut between the 80– and 110-kD marker and at50kD to probe simultaneously phospho-or total MET, Akt, and ERK. Membranes were probed overnight at 4°C with primary antibodies diluted to 1/2,000 in 5% BSA and 0.1% sodium azide in PBS using specific total MET (#37-0100; Invitrogen), total ERK2 (#SC-154; Tebu-bio), phospho-MET (Y1234/ 1235, cloneCD26, #3077; Cell Signaling), phospho-Akt (S473, clone CD9E, #4060; Cell Signaling), phospho-ERK (T202/Y204, clone E10, #9106; Cell Signaling). After extensive washing with PBS–0.05% Tween 20, incubation was followed with anti-mouse (#115-035-146) or anti-rabbit (#711-035-152) peroxidase-conjugated IgG secondary antibodies (Jackson Immuno Research) diluted to 1/30,000 in PBS-casein0.2%.Protein–antibody complexes were visualized by chemiluminescence with the SuperSignal West Dura Extended Duration Substrate (Thermo Fisher Scientific) using a LAS-4000 imaging system (GE HeathCare Life Sciences) or X-ray films (CL-XposureTM Film; Thermo Fisher Scientific).

### 2.3. Body weight and body composition

Body weight was measured weekly, between 09: 00 and 10:00, unless otherwise stated. Body mass composition (amount of lean and fat mass) was assessed using an Echo Medical Systems EchoMRI 100 (EchoMRI, Houston, TX, USA) after 8 week of HF-CD and before treatment, after 3 weeks of treatment. A total of n = 20 CD and n = 50 HF-CD mice were used for body composition measurements.

### 2.4. Evaluation of glucose homeostasis

Oral glucose tolerance tests (OGTT) were performed at week 16 (after 8 week of HF-CD diet) and 19 (after 3 weeks of treatment). Mice were fasted for five hours before receiving glucose (2g/kg body weight; Glucose 30% B. Braun Medical) by oral gavage. Glycemia was measured using a glucometer (Glucofix Tech, Menarini Diagnostics) with a drop of blood samples taken from the tail vein at baseline (0 minute; T0) and at 15, 30, 45, 60, and 90 minutes after glucose administration. 20 µL of blood samples were also collected at the baseline and 15, 90 minutes after glucose gavage using capillary blood collection tube coated with heparin (Microvette® 300 Lithium heparin LH). Samples were immediately placed on ice. Plasma supernatants were collected by centrifugation of the blood samples at 4000 rpm for 10 minutes at 4°C. The collected plasma samples were then stored at –20°C and plasma insulin concentrations were measured using a wide-range ultrasensitive mouse insulin Enzyme-Linked Immunosorbent Assay (ELISA) kit (#90080) produced by Crystal Chem. 5μl of plasma collected at times 0, 15, 90 during the OGTT were analyzed according to the manufacturer’s instructions. Absorbance was measured at 450 nm with a reference wavelength of 630 nm using an EL808 microplate reader (BioTek Instruments). Insulin concentrations were determined by interpolation from the standard curve.

Insulin tolerance tests (ITT) were performed at week 16 (after 8 week of HF-CD) and 19 (after 3 weeks of treatment). Mice were fasted for five hours then administered insulin (0.5IU/kg body weight; NovoRapid Flexpen Insulin, Novo Nordisk) by i.p. injection. Glycemia during the test was measured in the same way and at the same time points as the glucose tolerance test, without collecting blood samples for furthers measurements.

### 2.5. Blood and tissue collection

At the end of the experiment, mice were euthanized by decapitation and the blood was collected into EDTA-coated tubes and centrifuged at 4,000 rpm for 10 min at 4°C. Plasma was stored at −20°C. Tissues were rapidly dissected, weighed, snap-frozen in liquid nitrogen, and stored at −80°C until further processing.

### 2.6. Histology

For histological analyses on frozen sections, one liver lobe was collected and fixed in 4% paraformaldehyde (PFA) for 48 h at 4°C under agitation. Samples were then sequentially incubated in 15% sucrose in PBS for 6–12 h, followed by 30% sucrose in PBS overnight. Tissues were subsequently embedded in O.C.T. compound, frozen, and stored at −80°C. Liver sections were cut at a thickness of 5 µm. Liver samples intended for paraffin embedding were fixed in 4% PFA for 24–48 h, followed by dehydration and paraffin embedding.

Hepatic lipid accumulation was assessed by Oil Red O staining on frozen liver sections. Prior to staining, the Oil Red O working solution was prepared by diluting the stock solution to 60% (6 mL Oil Red O solution with 4 mL distilled water) and filtered to prevent dye precipitation and aggregation on tissue sections. A 60% isopropanol solution was prepared in distilled water. All staining steps were performed in a humidified chamber. Liver sections were first rinsed in distilled water for 5 min and incubated in 60% isopropanol for 1 min. Sections were then stained with the 60% Oil Red O working solution for 10 min, followed by a 1-min incubation in 60% isopropanol. Sections were rinsed twice in distilled water for 5 min and counterstained with hematoxylin for 30 s. Excess hematoxylin was removed by rinsing with distilled water. Finally, sections were mounted using an aqueous mounting medium and stored at 4°C until image acquisition. Histological images were acquired under identical conditions across experimental groups, and quantitative image analyses were performed using QuPath software calculating by a pixel classifier the percentage of ORO positive (in red) and negative (in purple) area across the sample.

Hepatocellular ballooning was assessed on 5-µm-thick frozen liver sections stained with Oil Red O and counterstained with hematoxylin. Whole-slide images (WSIs), also used for the assessment of hepatic lipid accumulation, were analyzed using QuPath software (version 0.6).For each animal, five representative fields of the liver parenchyma were selected from whole-slide images acquired at ×20 magnification (0.22 µm/pixel) and examined for hepatocellular ballooning. Areas displaying sectioning or staining artifacts, as well as major vascular structures, were excluded from the analysis. Hepatocellular ballooning was identified based on morphological criteria, including enlarged hepatocytes displaying characteristic alterations in cytoplasmic morphology. The degree of hepatocellular ballooning was then semi-quantitatively assessed using an adaptation of the scoring system described by Kleiner *et al*. (Kleiner et al. 2005). A global score ranging from 0 to 2 was assigned to each animal after examination of the five fields: 0, no ballooned hepatocytes; 1, few ballooned hepatocytes; and 2, many ballooned hepatocytes and/or prominent ballooning. The analysis was performed blinded to the experimental groups to minimize assessment bias.

### 2.7. RNA extraction and RT-qPCR

Total RNA was isolated from mouse liver using the RNeasy Micro kit (Qiagen). The concentration of RNA samples was ascertained by measuring optical density at 260 nm. The integrity of RNA was confirmed by measuring the RIN (Bioanalyser 2100, AGILENT). The quality of RNA was verified by optical density absorption ratio OD 260nm / OD 280nm. To remove residual DNA contamination, the RNA samples were treated with DNAse RNAse-free (Qiagen) and purified with Rneasy mini column (Qiagen). 300 ng of total RNA from each sample was reverse transcribed with 40 U of M-MLV Reverse Transcriptase (Invitrogen, life technologies) using random hexamer primers.

Real time quantitative PCR amplification reactions were carried out in a LightCycler 480 detection system (Roche) using the LightCycler FastStart DNA Master plus SYBR Green I kit (Roche). 40ng of reverse transcribed RNA was used as a template for each reaction. All reactions were carried out in duplicate with no template control. The PCR conditions were 95°C for 10 min, followed by 40 cycles of 95°C for 10 sec, 60°C for 10 sec and 72°C for 10 sec. The mRNA transcript level for target genes was normalized against a ref gene. To compare target level, relative quantification was performed as outlined in Pfaffl M. et al. (Nucleic Acids Research, 2002, vol. 30, No. 9 e36). Ratio = (Eff target) ΔCp target (MEANcontrol – MEANsample) / (Eff ref) ΔCp ref(MEANcontrol-MEANsample).

### 2.8. Statistics

Data are presented as mean ± SEM. Statistical analyses were performed using GraphPad Prism software (GraphPad Software, San Diego, CA, USA). Comparisons between two groups were performed using an unpaired Student’s t-test. Comparisons among multiple groups were analyzed using one-way or two-way analysis of variance (ANOVA), when appropriate. For experiments involving repeated measurements over time, two-way repeated measures ANOVA was used. When significant main effects or interactions were detected, Bonferroni’s multiple comparisons test was applied for post hoc analyses. Statistical significance was set at p < 0.05.

## 3. Results

### 3.1. 1K1 is able to activate MET signaling with a dose-dependent effect

As illustrated in Figure 1A, 1K1 has been developed to activate c-MET and, consequently, the HGF signaling pathway in hepatocytes. To assess the in vivo ability of 1K1 to activate the HGF/c-MET pathway, the phosphorylation of c-MET and its downstream effectors, such as AKT and ERK, was analyzed by Western blot. Briefly, plasma samples from distinct mice injected with increasing concentrations of 1K1 (1250, 2500, and 5000 µg/kg, respectively) or vehicle were loaded onto the gel (Figure 1B). The WB analysis reveals a dose-dependent increase in MET phosphorylation as the amount of 1K1 injected to the mice increases (Figure 1B). A weak phosphorylation signal for MET is detected at 1250 µg/kg, whereas the signal becomes more pronounced at 2500 µg/kg and reaches its highest level at 5000 µg/kg. In contrast, no detectable MET phosphorylation is observed in the absence of 1K1 in the first well.

**Figure 1.**
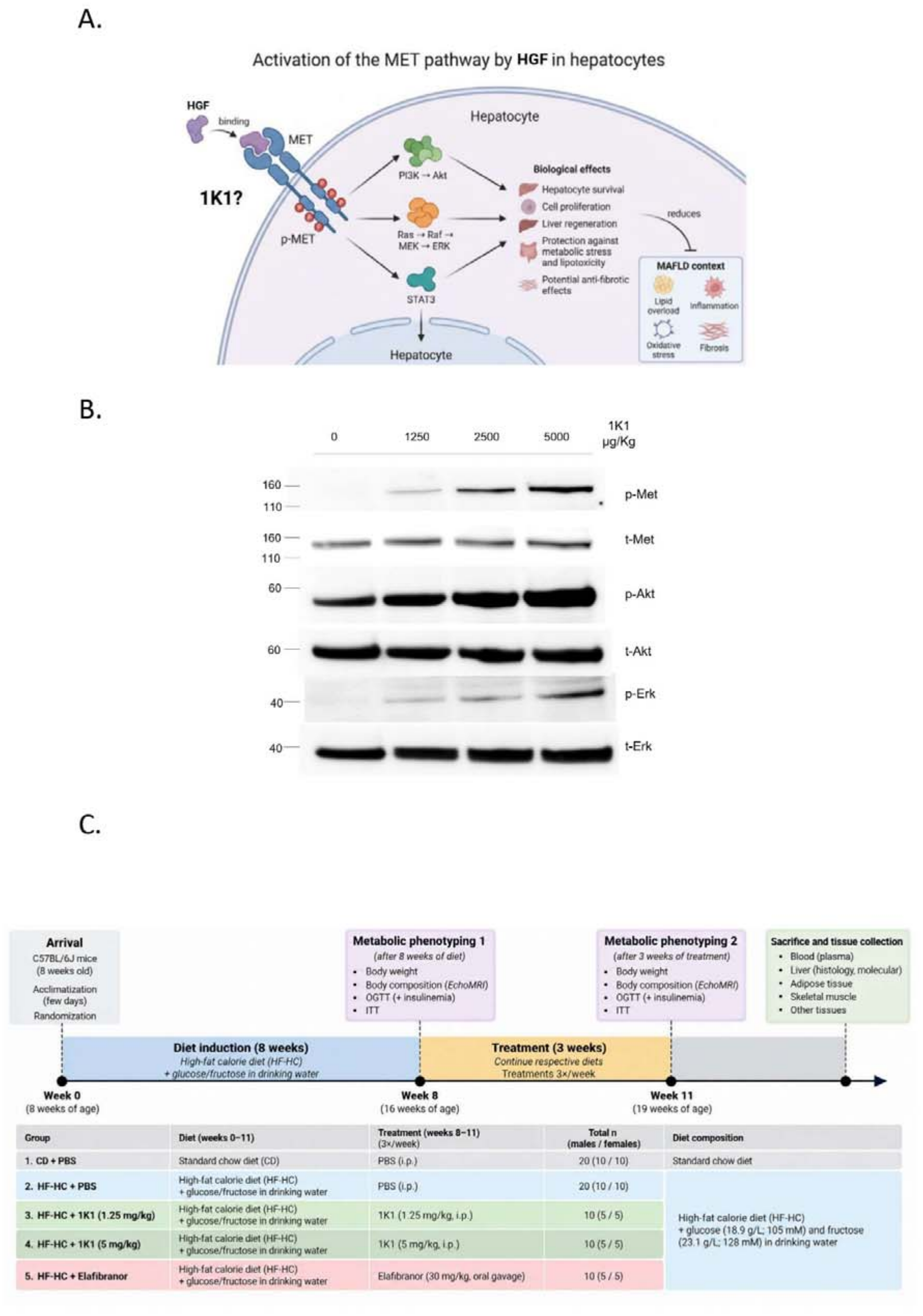
1K1 activates MET signaling and experimental design of the study. **(A)** Schematic representation of HGF/MET signaling and proposed 1K1-mediated MET activation in hepatocytes. **(B)** Dose-dependent activation of MET signaling by 1K1 in hepatocytes, assessed by phosphorylation of MET and the downstream signaling proteins AKT and ERK. **(C)** Experimental design of the in vivo study. Five groups of eight-week-old male and female C57BL/6J mice were fed either with a high-fat calorie diet (HF-HC) supplemented with glucose (18.9 g/L) and fructose (23.1 g/L) in the drinking water for 8 weeks. At 16 weeks of age, metabolic phenotyping was performed, including body weight and body composition measurements, oral glucose tolerance test (OGTT) with plasma insulin measurements, and insulin tolerance test (ITT). Mice were then treated three times per week for 3 weeks with PBS, 1K1 (1.25 or 5 mg/kg/day, i.p.), or elafibranor (30 mg/kg/day, oral gavage), while their respective diets were maintained. At 19 weeks of age, metabolic phenotyping was repeated before sacrifice and tissue collection. In parallel, a control cow diet group of 20 mice (10 males and 10 females) arrived at 16 weeks-old and was treated with PBS, to conducting the same protocol than the 4 others groups.

A similar trend is observed for the phosphorylation of AKT and ERK, which also increase in a dose-dependent manner with increasing concentrations of 1K1. Furthermore, this observation can be supported by the fact that the levels of total MET, AKT, and ERK (Fig. 2B: t-MET, t-AKT, and t-ERK) remain relatively constant regardless of the amount of 1K1 loaded into each well. This indicates that the observed increase in phosphorylation is not due to variations in the total amount of protein loaded into each well.

**Figure 2.**
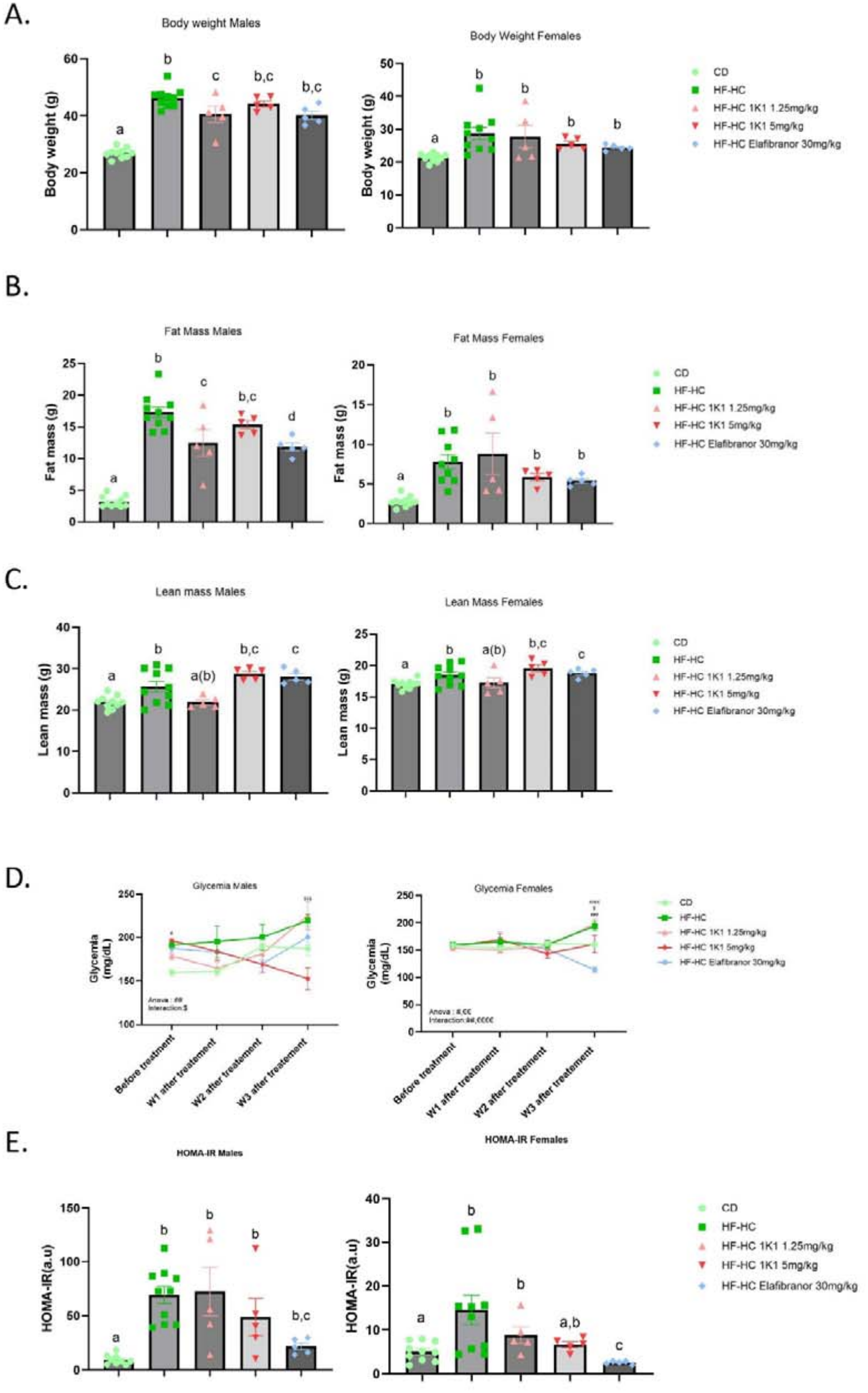
1K1 treatment modulates body composition, fasting glycemia and insulin resistance in HF-HC-fed mice. **(A)** Body weight in male and female mice following 3 weeks of treatment with PBS, 1K1 (1.25 or 5 mg/kg/day, i.p.) or elafibranor (30 mg/kg/day, oral gavage). **(B–C)** Fat mass **(B)** and lean mass **(C)** were assessed by EchoMRI at the end of the 3-week treatment period. **(D)** Fasting blood glucose levels were measured in the morning before treatment and weekly throughout the 3-week treatment period**. (E)** Insulin resistance was estimated at the end of the treatment period using the homeostatic model assessment of insulin resistance (HOMA-IR), calculated from fasting blood glucose and plasma insulin concentrations. CD mice receiving PBS were used as lean controls, while HF-HC-fed mice receiving PBS served as diet-induced metabolic controls. Data are presented separately for male and female mice and expressed as mean ± SEM. For body weight **(A)**, fat mass **(B)**, lean mass **(C)**, and HOMA-IR **(E)**, statistical analyses were performed using one-way ANOVA followed by Tukey’s multiple-comparisons test. Groups not sharing the same letter are significantly different (*p* < 0.05). For the evolution of fasting blood glucose **(D)**, statistical analyses were performed using two-way repeated-measures ANOVA followed by Bonferroni’s multiple-comparisons test. Statistical analyses were performed separately for male and female mice. For panel D, symbols indicate comparisons between HF-HC + PBS and the following groups: #, CD + PBS; *, HF-HC + 1K1 1.25 mg/kg/day; $, HF-HC + 1K1 5 mg/kg/day; and €, HF-HC + elafibranor 30 mg/kg/day. One, two, three, and four identical symbols indicate *p* < 0.05, *p* < 0.01, *p* < 0.001, and *p* < 0.0001, respectively.

We thus decided to use a low dose and a high dose (respectively 1.25 and 5 mg/kg) for the 3-week chronical study, as displayed in Figure 1C. The HF-HC-fed mice receiving PBS constituted the MASLD control group, whereas the groups treated with elafibranor (30 mg/kg/day) served as a pharmacological comparator, as its beneficial effects in the treatment of MAFLD have already been demonstrated in a mouse model. In parallel, a group of mice fed a control diet (CD) and receiving PBS served as the healthy control group. Metabolic phenotyping was performed before and after the three-week treatment period. The animals were then sacrificed, and tissue samples were collected to allow for a more detailed investigation of the mechanisms underlying the disease and the response to treatment (Fig. 1C).

### 3.2. 1K1 treatment showed beneficial effects on fat mass and basal glycemia under HF-HC diet

We first sought to demonstrate the impact of the diet on the induction of an obesity phenotype that could subsequently lead to the development of MAFLD. To this end, we assessed the metabolic effects of the diet by comparing the standard diet (CD) PBS group with the HF-HC PBS group. Body weight and body composition were therefore assessed after the treatment period, together with measurements of fasting blood glucose levels before and throughout the treatment period (Figure 2A–D). The results show a significant increase in body weight in both male and female HF-HC PBS mice compared with the CD PBS control groups (Fig. 2A). This increase was accompanied by a significant increase in fat mass (Fig. 2B) and higher fasting blood glucose levels compared with the CD PBS control groups (Fig. 2D). However, this latter effect was not observed in females, suggesting the establishment of phenotype that may differ according to sex.

We next investigated the effects of 1K1 administration on the metabolic consequences associated with the HF-HC diet. Body weight and body composition were assessed in male and female mice after three weeks of treatment with 1K1 at 1.25 or 5 mg/kg, or with elafibranor (active comparator) (Figure 2A–C). In males treated with 1K1 at 1.25 mg/kg, a significant reduction in body weight was observed compared with the HF-HC PBS control group. This effect was not observed in females (Fig. 2A). A similar profile was observed for body composition, with a significant reduction in fat mass in the same male group compared with the HF-HC PBS control group (Fig. 2B).

To determine whether these changes in body weight and body composition were accompanied by alterations in basal blood glucose levels, fasting blood glucose was measured before treatment initiation and then weekly throughout the three-week treatment period (Figure 2D). In males, a significant reduction in fasting blood glucose was observed in the group treated with 1K1 at 5 mg/kg compared with the HF-HC PBS control group (Week 3 after treatment: 152.4 ± 12.52 vs. 219.2 ± 6.84 mg/dL, $$$) (Fig. 2D). In females, a significant reduction in fasting blood glucose was also observed under the same conditions. In addition, females treated with elafibranor at 5 mg/kg also showed a significant reduction in fasting blood glucose compared with the HF-HC PBS control group (Week 3 after treatment: 161.2 ± 15.84 vs. 194.1 ± 8.71 mg/dL, $; 114.0 ± 5.40 vs. 194.1 ± 8.71 mg/dL, €€€€) (Fig. 2D).

In both genders, the HF-HC diet induced a significant increase in HOMA-IR compared with the CD + PBS control group (Figure 2E). Treatment with elafibranor at 30 mg/kg/day resulted in a decrease in this index, with significantly lower values than those observed in the HF-HC + PBS group. Treatment with 1K1 at 1.25 mg/kg does not significantly affect this index compared with the HF-HC + PBS group, however, mice treated with 1K1 at 5 mg/kg show lower HOMA-IR values, intermediate between those of the HF-HC + PBS and CD + PBS groups.

### 3.3. Glucose homeostasis is improved after 1K1 treatment

We further investigated 1K1 impact on glucose homeostasis by performing an oral glucose tolerance test (OGTT) after three weeks of treatment.

In males, mice fed the HF-HC diet and treated with PBS exhibited higher blood glucose levels following oral glucose administration compared with mice fed the standard diet and treated with PBS (T15: 413.5 ± 15.87 vs. 276.1 ± 12.35 mg/dL, ####) (Fig. 3A), further supporting the results described above. Regarding 1K1 treatment, no significant difference was observed in mice treated with 1K1 at 1.25 mg/kg compared with the HF-HC PBS control group. In contrast, administration of 1K1 at 5 mg/kg resulted in a significant reduction in blood glucose levels throughout the test compared with the HF-HC PBS control group (supported by ANOVA and Bonferroni post-hoc tests T30: 264.6 ± 18.72 vs. 378.1 ± 29.84 mg/dL, $$) (Fig. 3A). To determine whether changes in the glycemic response were associated with differences in insulin secretion, plasma insulin concentrations were measured by ELISA before glucose administration and at 15 and 90 minutes after oral glucose administration (Figure 3B). In males, no significant difference in basal insulin secretion was observed between the two 1K1 treatment groups and the HF-HC PBS control group. Fifteen minutes after glucose administration, insulin secretion was significantly increased in the HF-HC PBS group compared with the healthy control group, however, the increase in insulin secretion observed in the groups treated with 1K1 at either dose remained significantly lower than that observed in the HF-HC PBS group. At 90 minutes after oral glucose administration, insulin secretion was comparable among most groups, whereas the HF-HC PBS group still exhibited significantly elevated insulin levels compared with the other groups.

**Figure 3.**
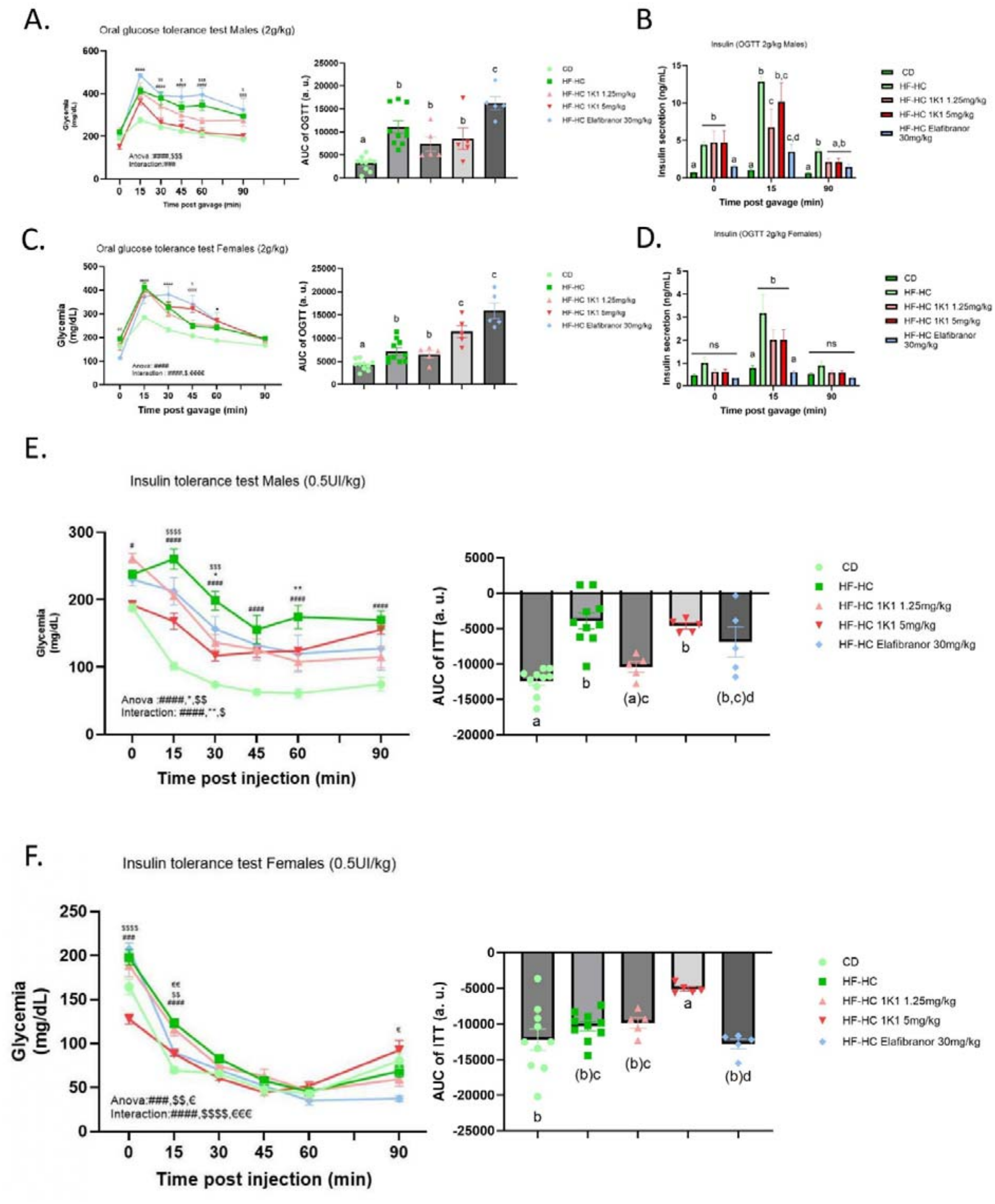
1K1 treatment differentially affects glucose tolerance, insulin response and insulin sensitivity in male and female HF-HC-fed mice. **(A, C)** Oral glucose tolerance test (OGTT) and corresponding area under the curve (AUC) in male **(A)** and female **(C)** mice following 3 weeks of treatment with PBS, 1K1 (1.25 or 5 mg/kg/day, i.p.) or elafibranor (30 mg/kg/day, oral gavage). Following a 5-h fasting period, mice received glucose (2 g/kg) by oral gavage and blood glucose levels were measured at the indicated time points. **(B, D)** Plasma insulin concentrations were measured at 0, 15 and 90 min during the OGTT in male **(B)** and female **(D)** mice. **(E, F)** Insulin tolerance test (ITT) and corresponding area under the curve (AUC) in male **(E)** and female **(F)** mice. Following a 5-h fasting period, mice received insulin (0.5 IU/kg, i.p.) and blood glucose levels were measured at the indicated time points. CD mice receiving PBS were used as lean controls, while HF-HC-fed mice receiving PBS served as diet-induced metabolic controls. Data are expressed as mean ± SEM. For OGTT AUC **(A, C)**, plasma insulin concentrations **(B, D)** and ITT AUC **(E, F)**, statistical analyses were performed using one-way ANOVA followed by Tukey’s multiple-comparisons test. Groups not sharing the same letter are significantly different (*p* < 0.05). For the OGTT **(A, C)** and ITT **(E, F)** time courses, statistical analyses were performed using two-way repeated-measures ANOVA followed by Bonferroni’s multiple-comparisons test. Statistical analyses were performed separately for male and female mice. For OGTT and ITT time courses, symbols indicate comparisons between HF-HC + PBS and the following groups: #, CD + PBS; *, HF-HC + 1K1 1.25 mg/kg/day; $, HF-HC + 1K1 5 mg/kg/day; and €, HF-HC + elafibranor 30 mg/kg/day. One, two, three, and four identical symbols indicate *p* < 0.05, *p* < 0.01, *p* < 0.001, and *p* < 0.0001, respectively.

In females, the OGTT also revealed a significant increase in blood glucose levels in the HF-HC PBS group compared with the healthy control group (T15: 411.5 ± 19.18 vs. 283.5 ± 5.49 mg/dL, ####). However, a significant increase in blood glucose levels was observed 45 minutes after oral glucose administration in mice treated with 1K1 at 5 mg/kg compared with the HF-HC PBS group (T45: 322.0 ± 17.75 vs. 248.5 ± 11.15 mg/dL, $) (Fig. 3C). These observations were further supported by AUC analysis, showing that the groups treated with 1K1 at 5 mg/kg and elafibranor at 30 mg/kg/day differed significantly from the other groups (Fig. 3C).

Plasma insulin concentrations measured during the OGTT showed a different pattern in females (Fig. 3D). No significant differences were observed between groups at 0 or 90 minutes. However, 15 minutes after glucose administration, a significant increase in insulin secretion was observed in the HF-HC PBS, compared to healthy controls, and 1K1 1.25 mg/kg, and 1K1 5 mg/kg showed a trend towards lower insulin secretion (Fig. 3D).

Of note, the elafibranor-treated groups (both males and females) displayed lower insulin secretion under basal (although not significant in females) or glucose-stimulated conditions, as expected given its insulin sensitizing effect (Perakakis et al. 2021) and justifying its use as an active comparator.

Overall, these results indicated that 1K1 treatment positively affected glucose tolerance and insulin secretion in treated animals, with effects that differed between male and female mice.

### 3.4. Treatment with 1K1 reduces liver lipid accumulation in HF-HC-fed mice

As described in Figure 1, in order to determine the impact of 1K1 on one of the key features of MAFLD, namely hepatic lipid accumulation, livers were collected and histological analysis was performed on 5-µm-thick liver sections to assess lipid accumulation using Oil Red O staining. This staining allows visualization of lipid deposits within the hepatic tissue (Figure 4A). Visual histological examination first revealed a marked accumulation of lipids in mice fed the HF-HC diet (Fig. 4A, panels 3 and 4) compared with control animals fed the CD diet (Fig. 4A, panels 1 and 2). In animals treated with 1K1, a visual reduction in hepatic lipid accumulation was observed in the groups treated with 1K1 at 1.25 mg/kg (panels 5 and 6) compared with the HF-HC PBS group. This reduction appeared even more pronounced in animals treated with 1K1 at 5 mg/kg. To quantitatively confirm these histological observations, the proportion of Oil Red O-positive area was determined from the liver sections (Fig. 4B).

**Figure 4.**
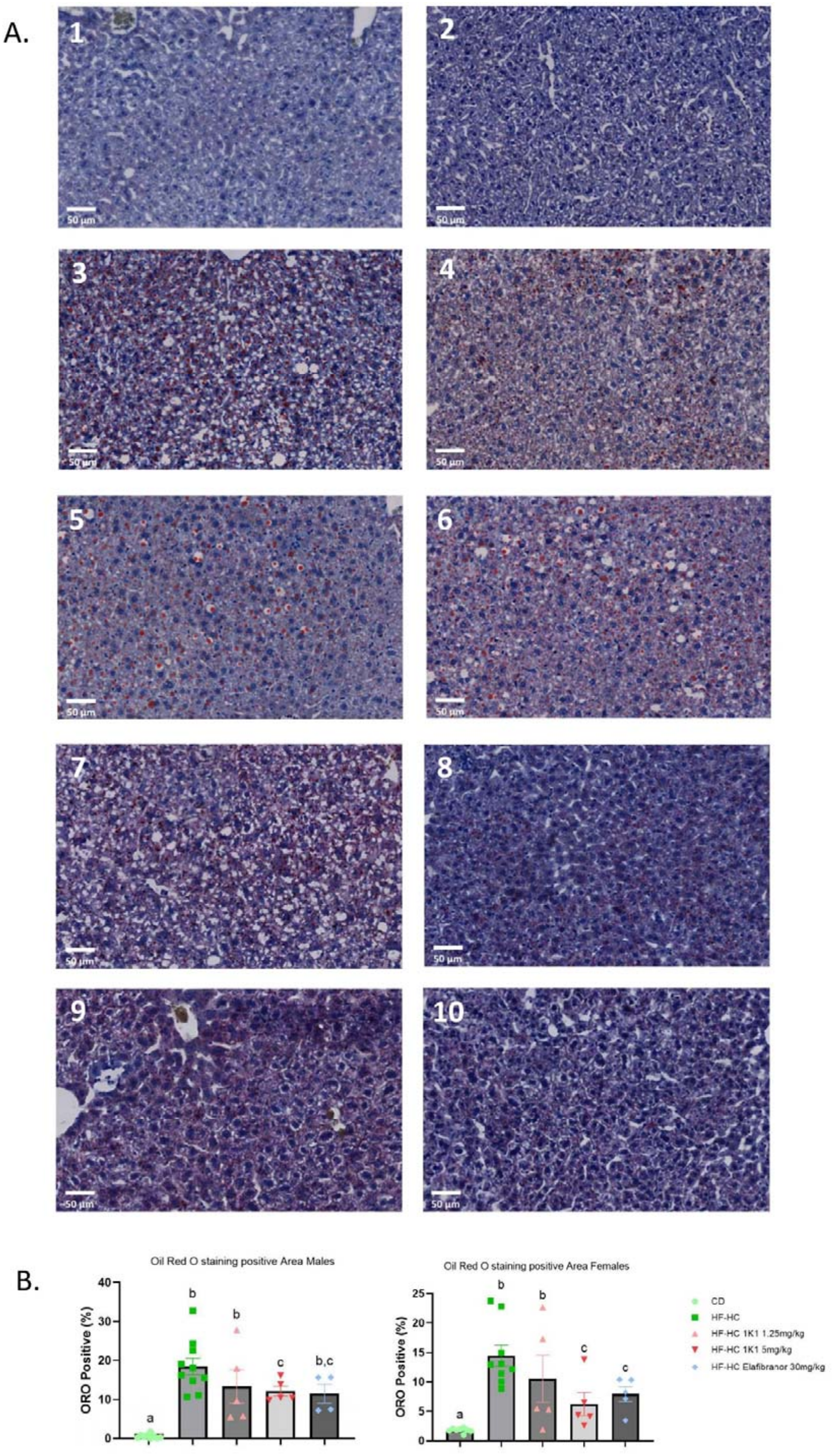
1K1 treatment reduces hepatic lipid accumulation in HF-HC-fed. **(A)** Representative images of Oil Red O-stained 5-µm-thick frozen liver sections from male and female mice following 3 weeks of treatment with PBS, 1K1 (1.25 or 5 mg/kg/day, i.p.) or elafibranor (5 mg/kg/day/day, oral gavage). Representative images correspond to: **(1–2)** CD + PBS, **(3–4)** HF-HC + PBS, **(5–6)** HF-HC + 1K1 1.25 mg/kg/day, **(7–8)** HF-HC + 1K1 5 mg/kg/day, and **(9–10)** HF-HC + elafibranor 30 mg/kg/day, with males shown on the left and females on the right. Images were acquired under identical conditions using a 20× objective. Scale bar, 50 µm. **(B)** Quantification of hepatic Oil Red O-positive area in male and female mice. Oil Red O staining was quantified using QuPath software and expressed as the percentage of Oil Red O-positive area relative to the total analyzed tissue area. CD mice receiving PBS were used as lean controls, while HF-HC-fed mice receiving PBS served as diet-induced metabolic controls. Data are expressed as mean ± SEM.). Statistical analyses were performed using one-way ANOVA followed by Tukey’s multiple-comparisons test. Groups not sharing the same letter are significantly different (p < 0.05), statistical analyses were also performed separately for male and female mice.

The visual observations described above were further supported by quantitative analysis. In males, the HF-HC diet resulted in a significant increase in the Oil Red O-positive area compared with the CD + PBS group (Fig. 4B). Furthermore, a significant reduction in Oil Red O-positive area was observed in the group treated with 1K1 at 5 mg/kg compared with the HF-HC PBS, the same effect was observed with the active comparator Elafibranor. A similar significant difference was observed in females. However, in this case, both the 1K1 5 mg/kg/day and elafibranor 30 mg/kg/day groups exhibited a significantly reduced Oil Red O-positive area compared with the HF-HC PBS and 1K1 1.25 mg/kg groups. Overall, these results demonstrated that treatment with 1K1 at 5 mg/kg significantly reduced the hepatic lipid accumulation induced by the HF-HC diet, regardless of sex.

To complement the histological characterization, a semi-quantitative ballooning score was assessed based on the literature and adapted from Kleiner et al.. No animal received a score of 2, regardless of the experimental group. In males, no hepatocellular ballooning was observed in the CD + PBS group, whereas 90% of animals fed the HF-HC diet exhibited a score of 1, with this distribution differing significantly from that of the control group (P = 0.0001). Treatment with 1K1 at 1.25 mg/kg reduced the proportion of animals exhibiting ballooning to 20%, with a significant difference compared with the HF-HC + PBS group (P = 0.017). At the dose of 5 mg/kg, 60% of animals exhibited a score of 1, with no significant difference compared with the HF-HC + PBS group (P = 0.2418). Finally, no ballooning was observed in males treated with elafibranor, with a distribution significantly different from that of the HF-HC + PBS group (P = 0.005) (Table 1). In females, ballooning remained rare, with only 10% of animals exhibiting a score of 1 in both the CD + PBS and HF-HC + PBS groups, whereas no ballooning was observed in the groups treated with 1K1 or elafibranor. However, no significant differences in score distribution were observed between the experimental groups in females (Table 1). Overall, the HF-HC diet induced hepatocellular ballooning predominantly in males. Under these conditions, treatment with 1K1 at 1.25 mg/kg was associated with a significant reduction in the frequency of ballooning, whereas no significant reduction was observed at the dose of 5 mg/kg.

**Table 1.**
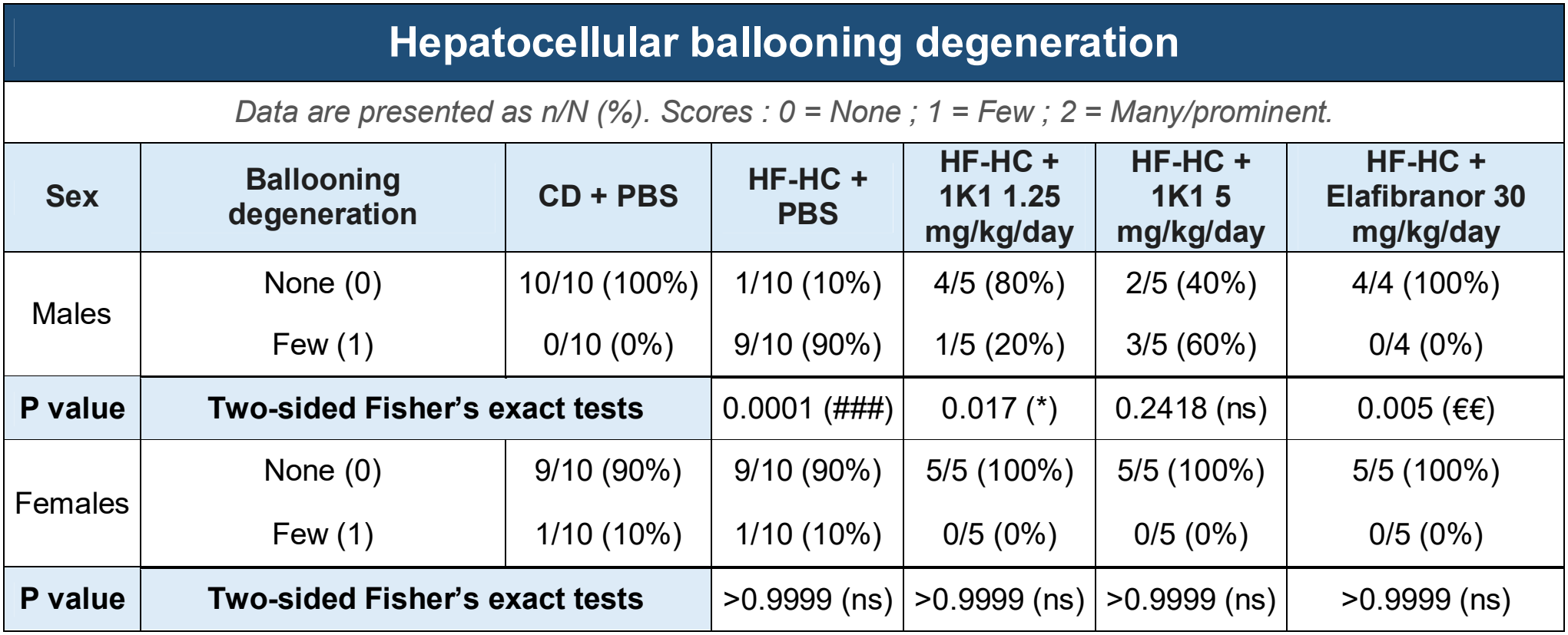
Semi-quantitative assessment of hepatocellular ballooning in male and female mice. Hepatocellular ballooning was assessed on 5-µm-thick frozen liver sections stained with Oil Red O and counterstained with hematoxylin. For each animal, five representative fields were examined and a global ballooning score was assigned according to an adaptation of the scoring system described by Kleiner et al. (2005): 0, no ballooned hepatocytes (None); 1, few ballooned hepatocytes (Few); and 2, many ballooned hepatocytes and/or prominent ballooning (Many/prominent). Data are expressed as the number and percentage of animals within each category [n/N (%)]. No animal was classified as score 2 in any experimental group. Statistical analyses were performed separately for male and female mice using two-sided Fisher’s exact tests comparing the distribution of ballooning scores between groups. Symbols indicate comparisons between HF-HC + PBS and the following groups: CD + PBS; #, HF-HC + 1K1 1.25 mg/kg/day; *, HF-HC + 1K1 5 mg/kg/day; $ and HF-HC + elafibranor 30 mg/kg/day; €. One, two, three, and four identical symbols indicate p < 0.05, p < 0.01, p < 0.001, and p < 0.0001, respectively. ns, not significant.

### 3.5. 1K1 treatment improves circulating and hepatic parameters

To complement the histological observations, we next assessed several hepatic and circulating parameters involved in lipid metabolism. The liver-to-body weight ratio, plasma triglyceride (TG) concentrations, hepatic triglyceride concentrations, and plasma non-esterified fatty acid (NEFA) concentrations were measured after three weeks of treatment with 1K1 or its active comparator, elafibranor (Table 1).

In males, no significant difference in the liver-to-body weight ratio was observed between the HF-HC PBS group and the groups treated with 1K1, regardless of the dose administered. In contrast, treatment with elafibranor resulted in a significant increase in this ratio compared with the HF-HC PBS group (4.67 ± 0.10 vs. 3.68 ± 0.13%, €€€€). Of note, hepatomegaly in rodents treated with elafibranor has been attributed to peroxisome and hepatocyte proliferation due to hyperresponsiveness in PPARα agonism (Tølbøl et al. 2018). As liver weight was not recorded in the CD + PBS control animals, this ratio could not be determined for this group. Regarding circulating lipid parameters, no significant difference in plasma TG concentrations was observed between HF-HC PBS mice and those treated with 1K1, despite numerically lower values in both treatment groups (1.43 ± 0.10 mmol/L for HF-HC + PBS vs. 1.21 ± 0.06 and 1.18 ± 0.22 mmol/L for 1K1 at 1.25 and 5 mg/kg, respectively). However, a significant reduction in plasma TG concentrations was observed in animals treated with elafibranor (0.97 ± 0.12 mmol/L, €). Similarly, plasma NEFA concentrations were not significantly affected by 1K1 treatment, whereas they were significantly reduced following elafibranor treatment compared with the HF-HC PBS group (0.29 ± 0.03 vs. 0.79 ± 0.06 mmol/L, €€€). At the hepatic level, the HF-HC diet induced a marked accumulation of triglycerides compared with the control diet (109.85 ± 7.45 vs. 9.03 ± 1.01 mg/g liver, ####). Treatment with 1K1 at 1.25 mg/kg resulted in a significant reduction in hepatic TG levels compared with the HF-HC PBS group (49.20 ± 18.43 vs. 109.85 ± 7.45 mg/g liver, ***). In contrast, no significant difference was observed at the 5 mg/kg dose (105.67 ± 16.32 mg/g liver). Elafibranor treatment also resulted in a marked reduction in hepatic TG levels (21.09 ± 1.90 mg/g liver, €€€€).

In females, as observed in males, no significant difference in the liver-to-body weight ratio was observed following treatment with 1K1 at either 1.25 or 5 mg/kg compared with the HF-HC PBS group. In contrast, this ratio was significantly increased in females treated with elafibranor (4.78 ± 0.04 vs. 3.68 ± 0.14%, €€€€). Regarding plasma TG levels, no significant difference was observed between the CD + PBS and HF-HC + PBS groups, nor following treatment with 1K1 at 1.25 mg/kg. However, a significant reduction was observed in females treated with 1K1 at 5 mg/kg compared with the HF-HC PBS group (0.80 ± 0.06 vs. 1.20 ± 0.21 mmol/L, $). Plasma TG levels were also lower in animals treated with elafibranor (0.75 ± 0.07 mmol/L), although not statistically significant. At the hepatic level, the HF-HC diet resulted in a significant increase in TG concentrations compared with control mice (46.24 ± 4.42 vs. 23.76 ± 3.06 mg/g liver, ####). While no significant difference was observed following treatment with 1K1 at 1.25 mg/kg, the 5 mg/kg dose resulted in a significant reduction in hepatic TG levels compared with the HF-HC PBS group (21.90 ± 3.07 vs. 51.86 ± 6.87 mg/g liver, $$). A significant reduction was also observed following elafibranor treatment (25.69 ± 1.77 mg/g liver, €€). Finally, plasma NEFA concentrations were significantly reduced in females treated with 1K1 at 1.25 mg/kg compared with the HF-HC PBS group (0.28 ± 0.10 vs. 0.68 ± 0.10 mmol/L, *). In contrast, no significant difference was observed at the 5 mg/kg dose or following elafibranor treatment.

Overall, these results indicate that 1K1 treatment is associated with changes in lipid metabolism that differ according to sex and administered dose. A reduction in hepatic triglyceride levels was observed at 1.25 mg/kg in males, whereas this effect was observed at 5 mg/kg in females. In females, treatment with 5 mg/kg was also associated with a reduction in plasma triglyceride levels, whereas the 1.25 mg/kg dose reduced plasma NEFA concentrations.

### 3.6. 1K1 treatment modulates the expression of hepatic genes involved in metabolism and the stress response in HF-HC-fed mice

To further investigate the effect of 1K1 on MAFLD, liver samples were used to assess, by RT-qPCR, the relative expression of several hepatic genes involved in inflammation (TNFα), tissue remodeling (Tgfb2, αSMA, Col4a3, and Col1a1), glucose metabolism (PCK1 and G6Pase), as well as various pathways associated with metabolism and the cellular stress response (FTO, Hmox1, and ATF3) (Table 2).

**Table 2.** Effects of 1K1 treatment on hepatic and circulating lipid parameters in HF-HC-fed mice. Hepatomegaly, plasma triglycerides **(TG)**, hepatic triglycerides **(TG)**, and plasma non-esterified fatty acids **(NEFA)** were assessed in male and female mice following 3 weeks of treatment with PBS, 1K1 (1.25 or 5 mg/kg/day, i.p.) or elafibranor (30 mg/kg/day, oral gavage). CD mice receiving PBS were used as lean controls, while HF-HC-fed mice receiving PBS served as diet-induced metabolic controls. Hepatomegaly is expressed as liver weight relative to body weight (% BW). Data are presented as mean ± SEM, with the number of animals analyzed for each parameter indicated in parentheses. Statistical analyses were performed separately for male and female mice using unpaired two-tailed Student’s t-tests. Symbols indicate comparisons between HF-HC + PBS and the following groups: CD + PBS; #, HF-HC + 1K1 1.25 mg/kg/day; *, HF-HC + 1K1 5 mg/kg/day; $ and HF-HC + elafibranor 30 mg/kg/day; €. One, two, three, and four identical symbols indicate p < 0.05, p < 0.01, p < 0.001, and p < 0.0001, respectively. Liver weight was not recorded for CD + PBS group.

| ***Condition*** | ***CD + PBS*** | ***HF-HC + PBS*** | ***HF-HC + 1K1 1.25 mg/kg/day*** | ***HF-HC + 1K1 5<br>mg/kg/day*** | ***HF-HC + Elafibranor 30 mg/kg/day*** |
|---|---|---|---|---|---|
| ***MALES*** |  |  |  |  |  |
| *Ratio Liver/Body Weight (%)* | — | 3.68 ± 0.13<br>(n=10) | 3.75 ± 0.21<br>(n=5) | 4.18 ± 0.20<br>(n=5) | 4.67 ± 0.10 (€€€€)<br>(n=4) |
| *Plasma TG (mmol/L)* | 1.25 ± 0.13<br>(n=9) | 1.43 ± 0.10<br>(n=8) | 1.21 ± 0.06<br>(n=5) | 1.18 ± 0.22<br>(n=5) | 0.97 ± 0.12 (€)<br>(n=4) |
| *Hepatic TG (mg/g liver)* | 9.03 ± 1.01<br>(n=10) | 109.85 ± 7.45 (####)<br>(n=10) | 31.80 ± 7.82 (****)<br>(n=4) | 105.7 ± 16.32<br>(n=5) | 21.09 ± 1.90 (€€€€)<br>(n=4) |
| *NEFA (mmol/L)* | 0.79 ± 0.05<br>(n=8) | 0.79 ± 0.06<br>(n=8) | 0.47 ± 0.22<br>(n=4) | 0.67 ± 0.11<br>(n=5) | 0.29 ± 0.03 (€€€)<br>(n=4) |
| ***FEMALES*** |  |  |  |  |  |
| *Ratio Liver/Body Weight (%)* | — | 3.68 ± 0.14<br>(n=10) | 3.79 ± 0.14<br>(n=5) | 3.59 ± 0.07<br>(n=5) | 4.78 ± 0.04 (€€€€)<br>(n=5) |
| *Plasma TG (mmol/L)* | 1.36 ± 0.04<br>(n=9) | 1.02 ± 0.10 (##)<br>(n=9) | 1.04 ± 0.14<br>(n=4) | 0.80 ± 0.06<br>(n=5) | 0.75 ± 0.07<br>(n=5) |
| *Hepatic TG (mg/g liver)* | 23.76 ± 3.06<br>(n=9) | 46.24 ± 4.42 (###)<br>(n=9) | 37.28 ± 6.44<br>(n=5) | 21.90 ± 3.07 (\$\$)<br>(n=5) | 25.69 ± 1.77 (€€)<br>(n=5) |
| *NEFA (mmol/L)* | 0.96 ± 0.09<br>(n=9) | 0.68 ± 0.10<br>(n=10) | 0.28 ± 0.10 (*)<br>(n=4) | 0.43 ± 0.06<br>(n=5) | 0.37 ± 0.03<br>(n=5) |

**Table 3.** Effects of 1K1 treatment on relative hepatic gene expression in HF-HC-fed mice. Relative hepatic mRNA expression of TNFα, Tgfβ2, PCK1, FTO, αSMA, G6Pase, Hmox1, Col4a3, Col1a1, and ATF3 was assessed by RT-qPCR in male and female mice following 3 weeks of treatment with PBS, 1K1 (1.25 or 5 mg/kg/day, i.p.) or elafibranor (30 mg/kg/day, oral gavage). CD mice receiving PBS were used as lean controls, while HF-HC-fed mice receiving PBS served as diet-induced metabolic controls. Data are presented as mean ± SEM, with the number of animals analyzed for each gene and experimental group indicated in parentheses. Statistical analyses were performed separately for male and female mice using unpaired two-tailed Student’s t-tests. Symbols indicate comparisons between HF-HC + PBS and the following groups: CD + PBS; #, HF-HC + 1K1 1.25 mg/kg/day; *, HF-HC + 1K1 5 mg/kg/day; $ and HF-HC + elafibranor 30 mg/kg/day; €. One, two, three, and four identical symbols indicate p < 0.05, p < 0.01, p < 0.001, and p < 0.0001, respectively. **TNF**_α_, tumor necrosis factor alpha; **Tgfb2**, transforming growth factor beta 2; **PCK1**, phosphoenolpyruvate carboxykinase 1; **FTO**, fat mass and obesity-associated protein; _α_**SMA**, alpha-smooth muscle actin; **G6Pase**, glucose-6-phosphatase; **Hmox1**, heme oxygenase 1; **Col4a3**, collagen type IV alpha 3 chain; **Col1a1**, collagen type I alpha 1 chain; **ATF3,** activating transcription factor 3; **RT-qPCR**, reverse transcription quantitative polymerase chain reaction.

| ***Gene*** | ***CD + PBS*** | ***HF-CD + PBS*** | ***HF-CD + 1K1<br>1.25 mg/kg/day*** | ***HF-CD + 1K1<br>5 mg/kg/day*** | ***HF-CD + Elafibranor 30 mg/kg/day*** |
|---|---|---|---|---|---|
| ***MALES*** |  |  |  |  |  |
| *TNFalpha* | 0.25 ± 0.08<br>(n=9) | 4.03 ± 1.24 (##)<br>(n=10) | 2.35 ± 0.65<br>(n=5) | 7.66 ± 1.72<br>(n=5) | 0.23 ± 0.06 (€€)<br>(n=5) |
| *Tgfb2* | 0.79 ± 0.21<br>(n=8) | 0.31 ± 0.06 (#)<br>(n=9) | 0.39 ± 0.08<br>(n=4) | 0.41 ± 0.03<br>(n=5) | 0.40 ± 0.06<br>(n=5) |
| *PCK1* | 0.49 ± 0.10<br>(n=10) | 1.89 ± 0.29 (###)<br>(n=8) | 1.11 ± 0.18<br>(n=5) | 0.84 ± 0.07 (\$)<br>(n=4) | 2.73 ± 0.95<br>(n=4) |
| *FTO* | 1.22 ± 0.29<br>(n=10) | 1.41 ± 0.10<br>(n=10) | 1.05 ± 0.18<br>(n=5) | 1.41 ± 0.34<br>(n=5) | 1.37 ± 0.30<br>(n=5) |
| *aSMA* | 0.23 ± 0.05<br>(n=9) | 0.17 ± 0.05<br>(n=10) | 0.30 ± 0.14<br>(n=5) | 0.10 ± 0.03<br>(n=5) | 0.21 ± 0.08<br>(n=5) |
| *G6Pase* | 0.55 ± 0.22<br>(n=8) | 0.84 ± 0.53<br>(n=8) | 0.28 ± 0.09<br>(n=5) | 0.29 ± 0.10 (\$)<br>(n=4) | 1.71 ± 0.92<br>(n=4) |
| *Hmox1* | 1.11 ± 0.37<br>(n=10) | 5,08 ± 1.58 (#)<br>(n=8) | 2.73 ± 0.07<br>(n=4) | 1.71 ± 0.37<br>(n=4) | 0.35 ± 0.07 (€€)<br>(n=4) |
| *Col4a3* | 0.11 ± 0.03<br>(n=10) | 0.05 ± 0.02<br>(n=10) | 0.03 ± 0.01<br>(n=5) | 0.07 ± 0.03<br>(n=5) | 0.11 ± 0.02 (€)<br>(n=5) |
| *Col1a1* | 0.13 ± 0.04<br>(n=10) | 0.07 ± 0.01<br>(n=8) | 0.05 ± 0.01<br>(n=5) | 0.03 ± 0.01<br>(n=4) | 0.05 ± 0.02<br>(n=4) |
| *ATF3* | 0.51 ± 0.13<br>(n=10) | 1.89 ± 0.57 (#)<br>(n=8) | 1.58 ± 0.50<br>(n=5) | 7.67 ± 1.57 (\$\$)<br>(n=4) | 5.17 ± 2.85<br>(n=4) |
| ***FEMALES*** |  |  |  |  |  |
| *TNFalpha* | 0.47 ± 0.08<br>(n=8) | 0.81 ± 0.16<br>(n=10) | 0.30 ± 0.06 (*)<br>(n=5) | 0.55 ± 0.19<br>(n=5) | 0.49 ± 0.10<br>(n=5) |
| *Tgfb2* | 1.24 ± 0.47<br>(n=6) | 0.38 ± 0.07 (#)<br>(n=9) | 0.66 ± 0.11<br>(n=5) | 0.19 ± 0.03<br>(n=4) | 1.42 ± 0.58 (€)<br>(n=5) |
| *PCK1* | 0.88 ± 0.24<br>(n=9) | 2.75 ± 0.34 (###)<br>(n=9) | 2.57 ± 0.79<br>(n=5) | 1,12 ± 0.11 (\$)<br>(n=4) | 2.16 ± 0.28<br>(n=5) |
| *FTO* | 1.62 ± 0.33<br>(n=10) | 1.66 ± 0.15<br>(n=10) | 1.20 ± 0.12<br>(n=5) | 1.43 ± 0.45<br>(n=5) | 2.76 ± 0.39 (€)<br>(n=5) |
| *aSMA* | 0.27 ± 0.06<br>(n=8) | 0.13 ± 0.04<br>(n=7) | 0.25 ± 0.04<br>(n=5) | 0.17 ± 0.06<br>(n=5) | 0.39 ± 0.09 (€)<br>(n=5) |
| *G6Pase* | 1.36 ± 0.32<br>(n=9) | 1.70 ± 0.43<br>(n=9) | 0.81 ± 0.18<br>(n=5) | 2.17 ± 0.66<br>(n=4) | 2.18 ± 0.59<br>(n=4) |
| *Hmox1* | 2.77 ± 0.84<br>(n=10) | 1.22 ± 0.13<br>(n=9) | 0.95 ± 0.09<br>(n=5) | 0.62 ± 0.18 (\$)<br>(n=3) | 0.68 ± 0.12 (€)<br>(n=5) |
| *Col4a3* | 0.31 ± 0.08<br>(n=9) | 0.11 ± 0.02 (#)<br>(n=10) | 0.10 ± 0.03<br>(n=5) | 0.10 ± 0.03<br>(n=5) | 0.16 ± 0.02<br>(n=4) |
| *Col1a1* | 0.18 ± 0.05<br>(n=9) | 0.08 ± 0.03<br>(n=8) | 0.06 ± 0.01<br>(n=5) | 0.02 ± 0.01<br>(n=3) | 0.15 ± 0.05<br>(n=5) |
| *ATF3* | 0.77 ± 0.16<br>(n=9) | 0.70 ± 0.17<br>(n=9) | 0.27 ± 0.03 (*)<br>(n=5) | 0.16 ± 0.04 (\$)<br>(n=3) | 0.45 ± 0.10<br>(n=5) |

In males, the HF-HC diet induced a significant increase in TNFα expression compared with the CD + PBS control group (4.03 ± 1.24 vs. 0.25 ± 0.08, ##), as well as increases in PCK1 (1.89 ± 0.29 vs. 0.49 ± 0.10, ###), Hmox1 (5.08 ± 1.58 vs. 1.11 ± 0.37, #), and ATF3 (1.89 ± 0.57 vs. 0.51 ± 0.13, #). Conversely, Tgfb2 expression was significantly decreased in HF-HC + PBS mice compared with CD + PBS controls (0.31 ± 0.06 vs. 0.79 ± 0.21, #). No significant diet-related differences were observed for G6Pase, FTO, αSMA, Col4a3, or Col1a1. Regarding the effects of 1K1 in males, no significant changes in the expression of TNFα, G6Pase, Tgfb2, FTO, αSMA, Hmox1, Col4a3, or Col1a1 were observed compared with the HF-HC + PBS group. In contrast, treatment with 1K1 at 5 mg/kg significantly decreased PCK1 expression (0.84 ± 0.07 vs. 1.89 ± 0.29, $) as well as G6Pase expression (0.29 ± 0.1 vs. 0.84 ± 0.53, $). Finally, a significant increase in ATF3 expression was observed at the 5 mg/kg dose (7.67 ± 1.57 vs. 1.89 ± 0.57, $$). Treatment with elafibranor significantly decreased TNFα (0.23 ± 0.06 vs. 4.03 ± 1.24, €€) and Hmox1 (0.35 ± 0.07 vs. 5.08 ± 1.58, €€) expression, while increasing Col4a3 expression (0.11 ± 0.02 vs. 0.05 ± 0.02, €).

In females, the HF-HC diet also induced several changes in gene expression. Tgfb2 expression was significantly decreased compared with the CD + PBS group (0.38 ± 0.07 vs. 1.24 ± 0.47, #), whereas PCK1 expression was significantly increased (2.75 ± 0.34 vs. 0.88 ± 0.24, ###). A significant decrease in Col4a3 expression was also observed (0.11 ± 0.02 vs. 0.31 ± 0.08, #). In contrast, no significant differences were observed for TNFα, FTO, αSMA, G6Pase, Hmox1, Col1a1, or ATF3 between the CD + PBS and HF-HC + PBS groups. Following treatment with 1K1, TNFα expression was significantly decreased in females receiving 1.25 mg/kg (0.30 ± 0.06 vs. 0.81 ± 0.16,*). At the 5 mg/kg dose, a significant decrease in PCK1 expression was observed (1.12 ± 0.11 vs. 2.75 ± 0.34, $), as well as a decrease in Hmox1 expression (0.62 ± 0.18 vs. 1.22 ± 0.13, $). ATF3 expression was also significantly decreased at both 1K1 doses, reaching 0.27 ± 0.03 (*) at 1.25 mg/kg and 0.16 ± 0.04 ($) at 5 mg/kg, compared with 0.70 ± 0.17 in the HF-HC + PBS group. No significant 1K1-induced changes were observed in the expression of Tgfb2, FTO, αSMA, G6Pase, Col4a3, or Col1a1. Finally, in females treated with elafibranor, a significant increase in the expression of Tgfb2 (1.42 ± 0.58 vs. 0.38 ± 0.07, €), FTO (2.76 ± 0.39 vs. 1.66 ± 0.15, €), and αSMA (0.39 ± 0.09 vs. 0.13 ± 0.04, €) was observed compared with the HF-HC + PBS group. Conversely, Hmox1 expression was significantly decreased (0.68 ± 0.12 vs. 1.22 ± 0.13, €). No significant differences were observed for the other genes analyzed.

Overall, these results show that 1K1 treatment alters the expression of several hepatic genes in a sex– and dose-dependent manner. At 5 mg/kg, a decrease in PCK1 expression was observed in both males and females, whereas changes in TNFα, Hmox1, and ATF3 expression differed according to sex and dose. In contrast, under the experimental conditions used, 1K1 did not significantly alter the expression of the tissue remodeling markers Tgfb2, αSMA, Col4a3, and Col1a1.

## 4. Discussion

We sought to investigate and characterize the effects of HGF/c-MET pathway activation by 1K1 on energy homeostasis and MAFLD in a mouse model of HF-HC-induced metabolic and hepatic disorders. To investigate these effects in a context reproducing several metabolic features associated with MASLD, male and female C57BL/6J mice were exposed for eight weeks to an HF-HC diet combined with glucose and fructose supplementation in the drinking water. We demonstrated first that 1K1 was indeed able to activate MET and its downstream signaling pathways, by Western-Blot analysis, as shown by a dose-dependent increase in the phosphorylation of MET, AKT, and ERK, consistently with previously described HGF/Met signalization (Baldanzi and Graziani 2014). The increased phosphorylation of these proteins observed in response to 1K1 activation therefore confirmed our hypothesis regarding its efficacy and allowed us to define a low and a high dose (resp. 1.25 and 5 mg/kg/day) for further administration onto mice submitted to a HF-HC diet.

The interest in 1K1 lies in particular in its design as a derivative of NK1, a naturally occurring HGF variant consisting of the N-terminal domain and the first kringle domain. 1K1 contains two charge substitutions, K132E and R134E, within the K1 domain, which were introduced to reduce its interaction with the low-affinity binding site for heparan sulfate proteoglycans (HSPGs) (Ross et al. 2012).This particular feature is interesting from a therapeutic perspective, given that HGF is physiologically highly unstable and costly to produce and is also sequestered by HSPGs, which may limit its tissue distribution (de Nola et al. 2022). Thus, the use of a simplified and modified agonist of the HGF/MET pathway could make it possible to retain some of the biological properties of HGF while overcoming several limitations associated with the use of the native protein. Our observations are consistent with the work of Ross et al. (2012), who characterized 1K1 in primary human hepatocytes and in several mouse and rat models. The authors showed that 1K1 retains agonist activity and exerts proliferative and anti-apoptotic effects on hepatocytes. In their in vivo models, 1K1 increased hepatic DNA synthesis in mice, reduced fibrosis in a CCl_4_–induced liver injury model, and promoted the recovery of liver mass following partial hepatectomy in rats. These findings therefore demonstrate that the structural modifications leading to 1K1 do not abolish the agonist properties associated with MET activation and support its potential therapeutic interest in liver diseases. Of note, the HGF/c-MET pathway plays a major role in maintaining hepatic homeostasis and in tissue regeneration processes following injury. Activation of c-MET in hepatocytes notably engages the PI3K/AKT pathway, which is involved in cell survival and growth processes, as well as the RAS/RAF/ERK pathway, which is particularly involved in proliferative responses. Conversely, impaired MET signaling in mouse models disrupts liver regeneration (Trusolino et al. 2010). These properties have historically supported interest in the HGF/MET axis as a potential therapeutic target in liver injury and disease.

We then assessed in vivo the effects of a three-week treatment with two doses of 1K1 (1.25 and 5 mg/kg/day) in male and female mice fed an HF-HC diet, compared with PBS-treated animals and a group treated with elafibranor, a PPARα/δ agonist that has previously demonstrated beneficial effects in a mouse model (Ratziu et al. 2016; Briand et al. 2020), and highlighted several variations depending on the dose administered and the sex of the animals. We investigated glucose homeostasis, and evidenced an improvement of glucose tolerance in the treated groups, mainly in males, which was also associated with a decreased insulin secretion in response to glucose. This response differed markedly between males and females, further supporting the presence of a clear sexual dimorphism.

The HF-HC (plus high glucose-fructose in drinking water) group showed a significant increase in both body weight and fat mass compared with the CD control group, in both males and females. This phenotype is consistent with previous studies showing that the use of high-fat diets in C57BL/6J mice progressively induces obesity associated with various metabolic alterations, including increased adiposity, impaired glucose homeostasis and liver inflammation and steatosis (Pilling et al. 2021; Liu et al. 2018). Regarding the effects of 1K1 treatment on the parameters assessed here, the results interestingly showed that 1K1 induced changes in body composition that appeared to depend on both the administered dose and sex. In males, treatment with 1K1 at 1.25 mg/kg/day resulted in a significant decrease in body weight compared with HF-HC animals receiving PBS, which was associated with a significant reduction in fat mass. However, this effect was not observed in females, in which 1K1 treatment did not significantly alter body weight. These initial findings therefore suggested that pharmacological activation of the HGF/c-MET pathway by 1K1 influenced diet-induced weight gain and fat accumulation, but that this effect may be sex-dependent. Consistently with our finding in males, Muratsu et al. demonstrated that, in mouse models overexpressing HGF and exhibiting circulating HGF concentrations four to five times higher than those observed in wild-type (WT) mice, exposure to a high-fat diet for 14 weeks resulted in a lower increase in body weight and less accumulation of gonadal adipose tissue compared with WT mice exposed to the same diet, without significant change in food intake. Conversely, HGF neutralization in WT mice fed an HFD exacerbated some of the diet-induced metabolic alterations (Muratsu et al. 2017). In the current study, no change in food intake nor in locomotor activity has been evidenced (data not shown), thus pointing towards a direct metabolic effect of the 1K1 treatment.

We further reported here that, after three weeks of treatment, a significant decrease in fasting blood glucose was observed with the 5 mg/kg/day dose of 1K1 in both males and females compared with HF-HC animals receiving PBS. Consistently, several previous studies have highlighted a role for the HGF/c-MET axis in the regulation of glucose metabolism: c-MET has been shown to directly interact with the insulin receptor in the liver and to form a hybrid c-MET–INSR complex, promoting hepatic glucose uptake and decreasing hepatic glucose production (Fafalios et al. 2011). This study therefore supports our findings regarding the activation of c-MET by 1K1, as well as the activation of AKT, which is a central component of insulin signaling. We thus proposed that the improvement in blood glucose levels observed following 1K1 treatment may be related to an improvement in hepatic insulin responsiveness, in accordance with the observed down regulation of gluconeogenesis genes PEPCK and G6Pc. In addition, the gene coding for ATF3, activating transcription factor 3, a key regulator of systemic inflammation and known to reduce liver lipid accumulation and lipotoxicity (Hu et al. 2025), is strongly upregulated in males treated with 1K1 5mg/kg/day, in accordance with better glucose tolerance and lower steatosis, but female mice showed lower levels than males, even lower after treatment.

In the same line, a study published in 2019 showed that four weeks of HGF treatment in C57BL/6 mice exposed to a high-fat diet for 12 weeks significantly reduced fasting blood glucose levels and improved several parameters associated with insulin sensitivity, while also decreasing hepatic triglyceride and cholesterol accumulation (Jing et al. 2019). However, a particularly interesting finding emerged from our data: the effects observed on body composition and blood glucose levels do not appear to follow the same dose-response relationship to 1K1. In males, the reduction in body weight and fat mass was mainly observed at 1.25 mg/kg, whereas the decrease in fasting blood glucose and the improved glucose tolerance (during OGTT) was observed at 5 mg/kg. Therefore, at this stage, it does not seem possible to simply attribute the improvement in blood glucose levels to the reduction in fat mass. Rather, these findings may suggest that several mechanisms contribute to the metabolic effects of 1K1 and that their sensitivity to c-MET activation differs depending on the administered dose.

Finally, our data already highlight important differences between males and females, as the effect of 1K1 at 1.25 mg/kg on body weight and fat mass was observed in males but not in females, and no further improvement of glucose homeostasis was evidenced in females, whatever the dose, with glucose and insulin tolerance tests. Some features are converging: lower basal glycemia, lower lipid accumulation in liver (assessed by ORO methods) and decreased hepatic TG (measured by enzymatic assay), the later with a gender difference in the efficient dose. The semi-quantitative analysis of hepatocellular ballooning revealed a particularly marked sexual dimorphism. In males, 90% of HF-HC-fed animals exhibited a ballooning score of 1, (compared with none of the control animals), in females, only 10% of animals exhibited a score of 1. This score was significantly reduced in male mice treated with 1K1 at a dose of 1.25 mg/kg, with only 20% of animals exhibiting a score of 1. In contrast, no significant difference was observed at the dose of 5 mg/kg, despite the protective effect of this dose on lipid accumulation, as previously demonstrated by the Oil Red O (ORO) staining results. This discrepancy may be explained by the fact that hepatocellular ballooning is not a direct measure of hepatic lipid accumulation; rather, it reflects the presence or absence of hepatocellular injury involving various mechanisms, including lipotoxicity, oxidative stress, and cytoskeletal alterations. Consequently, a reduction in lipid accumulation, as evidenced by the ORO staining results, does not necessarily translate into a proportional improvement in the ballooning score. Nevertheless, studies conducted in a murine model of MASLD have shown that HGF treatment can concomitantly reduce lipid accumulation, inflammation, and hepatocellular ballooning, further supporting a protective role for the HGF/c-MET pathway against the hepatic and metabolic alterations characteristic of MASLD (Yang et al. 2018). The relatively short duration of the HF-HC diet (11 weeks) may explain the low hepatocellular ballooning degeneration in female, and the overall absence of gene expression change for the tissue remodeling markers Tgfb2, αSMA, Col4a3, and Col1a1 in both genders.

At this stage of the study, we cannot determine the underlying mechanisms responsible for this sexual dimorphism; however, our finding matches the differential effects of obesogenic diets and treatments responses observed in humans of both genders. Men and women exhibit major differences in terms of adipose tissue distribution, hormonal regulation, the functioning of neuroendocrine circuits, and the risk of metabolic complications (Kim et al. 2025). In women of reproductive age, estrogens preferentially promote lipid storage in subcutaneous adipose tissue, particularly in the gluteofemoral regions. This distribution, known as the gynoid pattern, is generally associated with a more favorable metabolic profile, characterized by greater insulin sensitivity and a lower risk of cardiovascular complications. In contrast, men tend to exhibit greater accumulation of abdominal visceral fat, a pattern referred to as android fat distribution. This distribution is strongly associated with insulin resistance (IR), dyslipidemia, and chronic inflammation, and may promote the development MASLD. Sex hormones also play a direct role in the regulation of energy homeostasis. In women, estrogens modulate the activity of POMC neurons and improve sensitivity to leptin and insulin, thereby contributing to the maintenance of energy balance. However, during the postmenopausal period, estrogen concentrations decline substantially, leading to a redistribution of fat toward the visceral compartment, a reduction in energy expenditure, and an increased risk of MASLD (Mauvais-Jarvis et al. 2013). In adult female mice, we showed that the HF-HC diet induced a less marked obesity as compared to same age male, with a lower basal glycemia and HOMA-IR, lower lipid infiltration and almost no ballooning, and may explain why we failed to see any improvement of glucose tolerance and insulin sensitivity upon 1K1 treatment. In the future it would be useful to test the MET agonist in older female mice, as well as in young ovariectomized mice (with low estrogen levels).

On the other hand, the effects of active comparator Elafibranor on body weight and composition, basal glycemia, HOMA-IR and hepatic steatosis were similar in males and females, highlighting that the PPARα/δ agonist acted on separated pathways than HGF/Met signaling. This point, together with the overall findings that 1K1 and elafibranor acted differentially on glucose homeostasis and liver gene expression, strongly supports the notion for an evaluation as 1K1/elafibranor combination therapy in the future.

